# Monosex *Macrobrachium rosenbergii* prawns for biocontrol of invasive parthenogenic *Procambarus virginalis* marbled crayfish: potential and predictions

**DOI:** 10.64898/2026.12.30.777571

**Authors:** Sharon Moscovitz, Shai A. Shaked, Noa Asculai, Mor Kishner, Eliahu D. Aflalo, Hanoch Glassner, Ofer Ovadia, Amir Sagi

**Author notes:** Correspondence: Amir Sagi, & Ofer Ovadia.

## Abstract

1. *Procambarus virginalis* is a parthenogenetic, highly invasive freshwater crayfish spreading worldwide. To minimize its impacts on natural habitats, conservation management tools are required to eradicate or suppress it. For biocontrol of *P. virginalis*, we propose using monosex populations of the freshwater prawn *Macrobrachium rosenbergii,* which cannot reproduce and have been sustainably used for biocontrol of snails in aquaculture.
2. We first investigated the predation rate, encounter rate, and handling time of *M. rosenbergii* against *P. virginalis* in a predation experiment. Thereafter, we assessed the size at which *M. rosenbergii* would be effective against *P. virginalis* in a 1:1 size gradient experiment. Finally, we modeled the effects of integrated pest management (IPM) strategies on an isolated *P. virginalis* population, including monosex *M. rosenbergii* biocontrol predation, habitat complexity, and culling.
3. Experimentally, large field-sized *M. rosenbergii* subdued small *P. virginalis* by the 100-h mark. *M. rosenbergii* subdued small and medium *P. virginalis*; furthermore, no reverse predation was recorded—*P. virginalis* did not subdue *M. rosenbergii*, even when it had the size advantage. Under conditions of low habitat complexity, predation, and culling, the model predicted up to a 78% extirpation probability over a 4-year intervention period. Early (vs. late) predation intervention increased extirpation probability by up to 61%.
4. *Synthesis and applications*. Monosex *M. rosenbergii* could be used for sustainable biocontrol of *P. virginalis* without risking the loss of biocontrol agents to predation by the target. No IPM could guarantee complete eradication of *P. virginalis,* but *M. rosenbergii* predation, especially early intervention, could be a cost-efficient tool for suppressing *P. virginalis* populations. Site-specific decision-making, considering the pros and cons of the presented IPM, should be considered for *P. virginalis* control. Any solution should be accompanied by educational and biosecurity measures.

## 1 INTRODUCTION

Invasive species pose a threat to biodiversity worldwide, and thus extensive resources are invested in managing and even eradicating them to reduce their environmental impact. Among these invasive species is the marbled crayfish, *Procambarus virginalis* Lyko 2017, which poses significant challenges for nature conservationists (Chucholl & Wendler, 2017; Gutekunst et al., 2021). The global spread of this species, which diverged from *Procambarus fallax*, likely originated from the aquarium pet trade (Scholtz et al., 2003; Vogt et al., 2015, 2018). It was probably introduced into the environment through intentional “humane” discarding of the excess offspring produced in home aquaria. Once introduced into water bodies, *P. virginalis* can spread through the hydrological system and even walk short distances to other freshwater bodies when conditions are humid (Guo et al., 2019; Yanai et al., 2024). The species is characterized by early and high fecundity and broad environmental tolerance. Above all, *P. virginalis* is an entirely female species that reproduces through parthenogenesis: the females clone themselves and do not require males to reproduce (Martin et al., 2016; Hossain et al., 2018). A single *P. virginalis* is enough to establish an entire population.

Detection and eradication of invasive crayfish have been attempted, mainly in Europe, using an array of methods: eDNA for detection, traps, manual harvesting (Dobrović et al., 2021), biocides (Peay et al., 2019), and biological control (Gherardi et al., 2011). Eradicating *P. virginalis* has proved particularly difficult due to its parthenogenetic nature. Manual removal with nets or traps is labor-intensive, and most have a size threshold that prevents the trapping of small (and sexually reproductive) individuals. Biocides, such as salt and bleach, are nonspecific and could harm other organisms in freshwater bodies already endangered by the *P. virginalis* invasion. Another possibility is using predators acting as biocontrol agents against *P. virginalis*. Biocontrol agents could also be generalists that indiscriminately harm nontarget species. However, if the predator could be controlled by conservation authorities, removed or eradicated with relative ease, then indirect harm to local biodiversity (if occurring) could be minimized.

We suggest such a predator against *P. virginalis*: monosex populations of the giant freshwater prawn, *Macrobrachium rosenbergii*. Such monosex populations are already being used in aquaculture as biocontrol agents in integrated pest management (IPM) of freshwater snails. With monosex populations, the absence of the other sex primarily controls the *M. rosenbergii* population and acts as a biosecurity measure (Savaya et al., 2020; Hopkins et al., 2021). Importantly, prawn monosex technology is already well established on a commercial scale (Shpak et al., 2017; Molcho et al., 2020).

Although considerable knowledge has accumulated on biocontrol of pest snails with monosex *M. rosenbergii* populations, it may not be directly extrapolated to biocontrol of *P. virginalis.* Economically, for more affordable IPM, the smallest *M. rosenbergii* size effective against *P. virginalis* should be determined. On the contrary, if the biocontrol agent is too small, it might become the prey in the system, as *P. virginalis* exhibits size-selective cannibalism and preys on smaller organisms (Mor et al., 2026). Furthermore, prior to field validation of the biocontrol strategy, IPM outcomes should be modeled, as has been done previously for the management of pests in agricultural contexts (Sebert-cuvillier et al., 2006; Gontijo & Carvalho, 2020). Thus, we suggest several steps for establishing monosex *M. rosenbergii* biocontrol against *P. virginalis.* First, testing the predation potential of *M. rosenbergii* against *P. virginalis* in the laboratory. Second, determining the smallest size *M. rosenbergii* effective against *P. virginalis*. Last, developing the first population model of *P. virginalis* that incorporates predation potential and IPM strategies.

## 2 Methods

*M. rosenbergii* females were chosen as the biocontrol agent, because all-female populations can be stocked at higher densities than all-male populations (Levy et al., 2017; Rahman et al., 2022; Wahl et al., 2025), while no differences in feeding behavior between the sexes were observed (Savaya et al., 2020). Experiments were conducted in 0.5-m^2^ aerated glass tanks, equipped with mechanical and biological filters, under a 12:12 light/dark photoperiod and 27 ± 3 °C. Naïve *M. rosenbergii* and *P. virginalis* were used to avoid learning bias from prior experience. The decapods were fed dry pellets *ad libitum*. On the first day of any experiment, additional feed (frozen bloodworms, artemia, cyclops) was provided. Feeding *ad libitum* was crucial for avoiding predation due to starvation and showing that predation was by choice. If any of the decapods molted, that tank was excluded from the analysis because feeding behavior differs around molting. Tanks were not enriched or equipped with shelters to allow observation in the least-complex environment possible.

### 2.1 Predation experiment

A proof-of-concept (POC) experiment was conducted to determine whether *M. rosenbergii* display predation potential over *P. virginalis* (for details, see Supporting Information, Section 1; Table S1, Figure S1). Thereafter, a predation experiment was conducted to assess the predation hazard of a 20–25 g *M. rosenbergii* predator for five 1–2 g *P. virginalis* over one week. Decapod vitality was checked twice a day during the first three days of the experiment and once a day for the remaining four. The experiment comprised 51 tanks in total: 37 experimental replicates (with predator), seven were eliminated due to molting events, and 14 control replicates (no predator).

Foraging traits were quantified using the random-predator equation developed to analyze the functional response of predators experiencing prey depletion (Rogers, 1972; Kotler & Brown, 1990; Ovadia et al., 2001). The following linearized form of the random predator equation was used to estimate the prey encounter rate *a* (in units of h^-1^) and the prey handling time *h* (in units of hours/prey), as previously described (Toscano et al., 2014; Islam et al., 2022; Moscovitz et al., 2026):

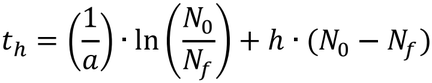

Where *t_h_* (in hours) is the total time spent foraging in the tank, *N_0_* is the initial number of *P. virginalis* in the tank, and *N_f_* is the final number of live *P. virginalis* in the tank. The first term on the right-hand side of the equation represents the total time spent searching for/encountering *P. virginalis*, and the second term is the total time spent handling the captured *P. virginalis*. If all *P. virginalis* in a tank have been predated, i.e., *N_f_* is 0, then the value of *N_f_* is taken as 0.01 to avoid mathematically invalid results. To capture the entire predation rate spectrum, the data were divided into 5-h time blocks within the experiment (up to 5-h, up to 10-h, up to 15-h, and so on), and the number of live *P. virginalis* remaining in each time block was recorded as the *N_f_* of that block.

### 2.2 Size gradient predation 1:1 experiment

In a one-on-one predation experiment, various size-grade combinations were investigated with the aim of determining the *M. rosenbergii* size that would be effective for biocontrol (Table 1), while assessing the threshold at which *M. rosenbergii* might be preyed on by *P. virginalis*. Due to morphological differences between the two species, size grades were based on weight (Table 1). The experimental plan followed the framework of previous studies on intraguild predation between two species of differing size grades (Barkae et al., 2014, 2017; Ovadia et al., 2020). The following combinations were tested, where Mr - *M. rosenbergii*, Pv - *P. virginalis*, and L, M, and S - large, medium and small, respectively: MrL vs. (|) PvL; MrL|PvM; MrL|PvS; MrM|PvL; MrM|PvM; MrM|PvS; MrS|PvL; MrS|PvM; and MrS|PvS. In addition, the combination, “field size” *M. rosenbergii* vs. small *P. virginalis* (MrF|PvS) was investigated, because the size defined in this experiment as ‘large’ for *M. rosenbergii* is, in fact, not considered to be large in aquacultural terms. Each combination was replicated seven or eight times across eight experimental rounds using a randomized block design, with each pair represented in each block. One decapod from each size category of each species was placed in a separate tank to account for background mortality. Vitality of the decapods was checked daily for the seven-day duration of the experiment.

**TABLE 1.**
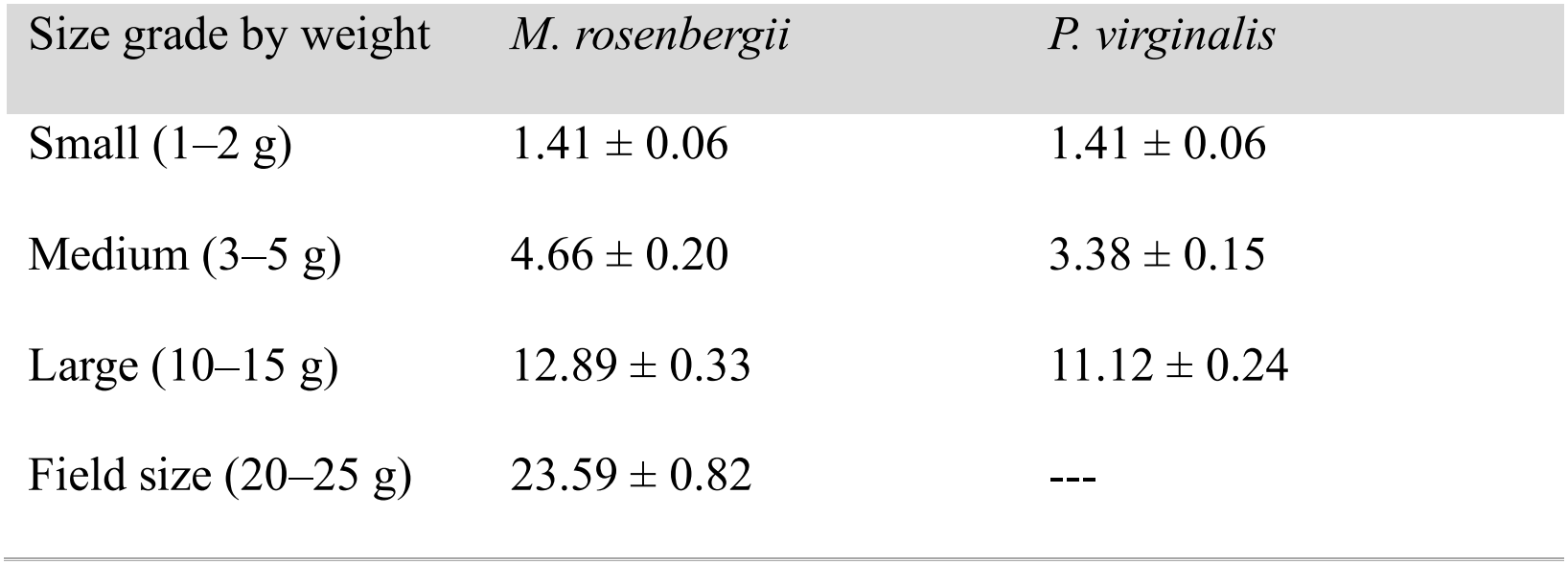
Size grades and mean weights (g) ± 1 SD, of *M. rosenbergii* and *P. virginalis*.

| Size grade by weight | *M. rosenbergii* | *P. virginalis* |
|---|---|---|
| Small (1–2 g) | 1.41 ± 0.06 | 1.41 ± 0.06 |
| Medium (3–5 g) | 4.66 ± 0.20 | 3.38 ± 0.15 |
| Large (10–15 g) | 12.89 ± 0.33 | 11.12 ± 0.24 |
| Field size (20–25 g) | 23.59 ± 0.82 | --- |

### 2.3 Model for IPM of *P. virginalis* in an isolated system

Modeling of the possible outcomes of IPM of *P. virginalis* was performed as described below. The model was constructed using R software version 4.3.3 (R Core Team, 2024).

#### 2.3.1 Stage matrix

The Lefkovitch stage matrix used in the model was constructed using detailed life-history traits of *P. virginalis* set at Stage 1, Stage 2, and Stage 3, corresponding to small, medium, and large individuals, respectively, for a time-step of one month. For a detailed explanation of life history trait parameters used, see Supporting Information Section 2.1. Thereafter, calculations of fecundity (F*i*), the probability of surviving and remaining in the stage (P*i*), and the probability of growing to the next stage (G*i*) were performed according to the workflow suggested by Crouse et al. (1987) and detailed in Unified Life Models (Legendre & Clobert, 1995). *P. virginalis* model parameters are detailed in Table 2. From these, the Lefkovitch stage projection matrix for *P. virginalis* emerges (Table 3). For detailed explanations, formulas and calculations of the Lefkovitch stage matrix construction, see Supporting Information Section 2.2.

**TABLE 2.**
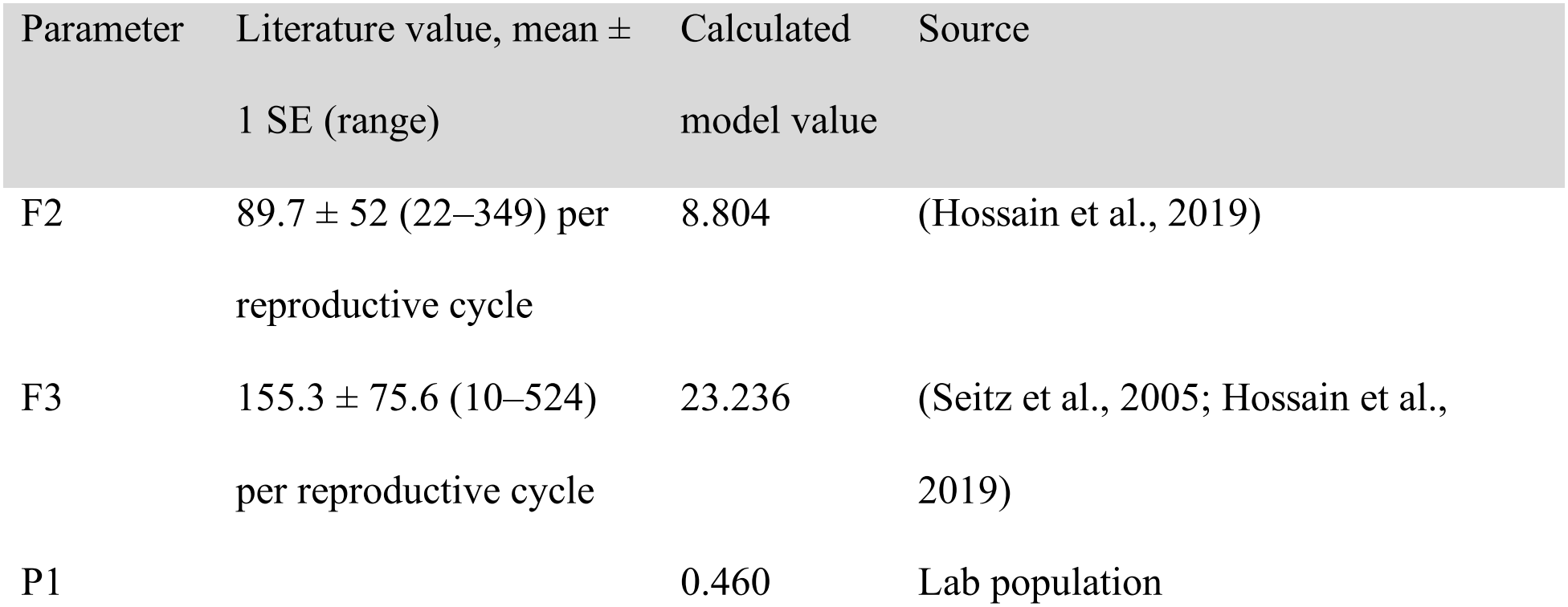
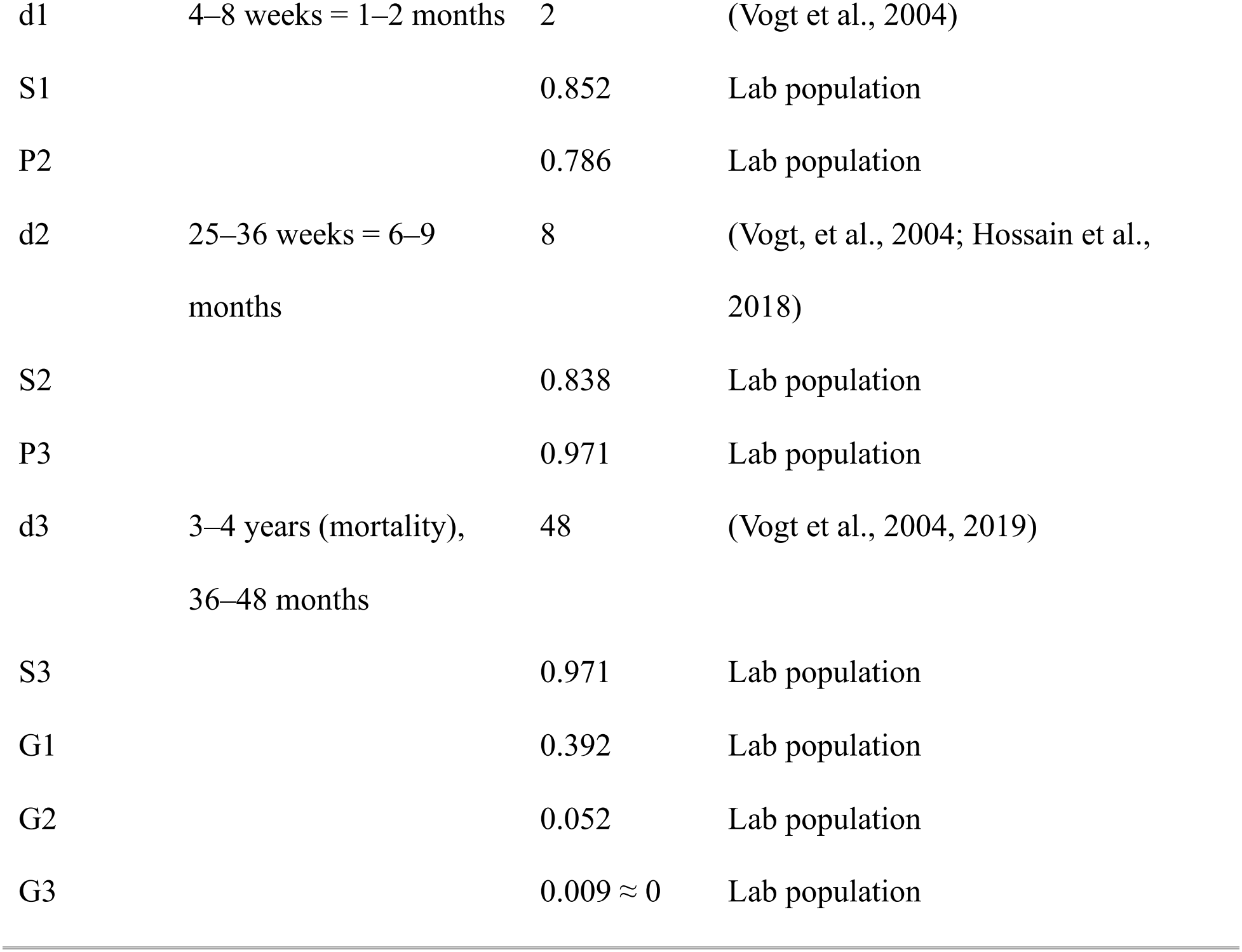
Model parameters and their sources for the Lefkovitch stage projection matrix. F*i –* fecundity in stage *i*, P*i* – the probability of surviving and remaining in stage *i*, d*i* – duration in stage *i* in the one-month time step of the model, S*i* – total survivorship within stage *i*, and G*i* – probability of surviving and growing from stage *i* to stage *j*. For detailed information and calculations, see Supporting Information, Section 2.2.

| Parameter | Literature value, mean ± 1 SE (range) | Calculated model value | Source |
|---|---|---|---|
| F2 | 89.7 ± 52 (22–349) per reproductive cycle | 8.804 | (Hossain et al., 2019) |
| F3 | 155.3 ± 75.6 (10–524) per reproductive cycle | 23.236 | (Seitz et al., 2005; Hossain et al., 2019) |
| P1 |  | 0.460 | Lab population |
| d1 | 4–8 weeks = 1–2 months | 2 | (Vogt et al., 2004) |
| S1 |  | 0.852 | Lab population |
| P2 |  | 0.786 | Lab population |
| d2 | 25–36 weeks = 6–9 months | 8 | (Vogt, et al., 2004; Hossain et al., 2018) |
| S2 |  | 0.838 | Lab population |
| P3 |  | 0.971 | Lab population |
| d3 | 3–4 years (mortality), 36–48 months | 48 | (Vogt et al., 2004, 2019) |
| S3 |  | 0.971 | Lab population |
| G1 |  | 0.392 | Lab population |
| G2 |  | 0.052 | Lab population |
| G3 |  | 0.009 ≈ 0 | Lab population |

**TABLE 3.** General form of a Lefkovitch stage projection matrix (left) and *P. virginalis* Lefkovitch stage projection matrix (right).

|  |  |  |  |  |  |  |
|---|---|---|---|---|---|---|
| P1 | F2 | F3 |  | 0.460 | 8.804 | 23.236 |
| G1 | P2 |  |  | 0.392 | 0.786 |  |
|  | G2 | P3 |  |  | 0.052 | 0.971 |

#### 2.3.2 Model projections

The model presented here was set to a 10-m^2^, spatially implicit, least-complex environment, based on an invaded waterhole in Haifa, Israel (Yanai et al., 2024), and assuming *P. virginalis* exclusively benthos dwellers. The initial population was based on the abundance of the authors’ laboratory-reared population, scaled to the dimensions of the model location, resulting in an initial population of 890 small, 570 medium and 150 large individuals (total 1,610) at assumed carrying capacity (K). For simplicity, the model assumes a ceiling-type K, allowing some demographic stochasticity when drawing per-stage K from a Poisson distribution parameterized by the initial stages’ abundance. If the modeled population size exceeded K, individuals from all stages were removed proportionally to their stage abundance at time *t*. This procedure accounts for intraspecies cannibalism, which is widespread among crayfish, with larger individuals cannibalizing smaller individuals (Vogt & Tolley, 2004).

Environmental stochasticity was incorporated by drawing survival (P*i* and G*i*; Table 2) from a beta distribution, assuming ±10% SD. Demographic stochasticity of survival was included by drawing the chance of survival, growth, or death from a multinomial distribution parameterized from their respective probabilities (Table 2). Fecundity of the surviving individuals was drawn from a normal distribution accounting for the mean, SD, and min-max range (Table 2) of each reproductive stage, respectively. The number of recruits was drawn from a Poisson distribution parameterized by the fecundity of each stage (Table 2). The number of individuals in each stage was conservatively rounded down to ensure no partial individuals. Each trajectory was repeated 1000 times and set to 60 time-steps (months) to obtain an average five-year estimate of the population. For each trajectory repetition, the finite population growth rate λ was calculated for each time step; then the geometric mean was calculated; thereafter, the mean finite growth rate λ was averaged arithmetically among the trajectory repetitions. If the population collapsed and λ_t_ = 0, the geometric finite growth rate of the trajectory was calculated up to λ_t-1_ to ensure that the entire trajectory did not become zero. To produce the same results with each run of the code, set.seed(42) was used.

##### Invasion dynamics

We simulated the population growth, starting from 10 medium-sized *P. virginalis* individuals, with the aim to explore population growth dynamics from the beginning of an invasion until K was reached. Such an initial population could simulate a person releasing their overstocked home aquarium into the environment, or spontaneous immigration from a nearby water source.

##### Predation

Adding four field-size *M. rosenbergii* individuals per square meter to the model gave a total of 40 biocontrol agents in the model’s implicit water hole, assuming the predators are constant or immediately replenished. The attack rate and handling times per hour, calculated from the predation experiment (see Results Section 3.1), were set as constant for small and medium *P. virginalis*, and adjusted to a monthly time frame, giving *h* = 0.010089 months for handling one *P. virginalis* individual and an encounter rate *a* = 451.584 1/months. For adjustment of *h* and *a* and theoretical offtake, see Supporting Information Section 2.3. The discrete model first calculates the recruitment as detailed above, and only then accounts for predation, which affects only the small and medium stages.

Mathematically, predation pressure should suffice to suppress the *P. virginalis* population in a least-complex habitat that resembles the experimental aquariums. In reality, habitats and invaded sites are more complex, since they include crevices, soft sediment for burrowing, pebbles, roots, and aquatic flora. Such habitat complexity could alter biocontrol success. We therefore added habitat complexity into the model, as follows.

##### Habitat complexity

Habitat complexity was expressed as the percentage of *P. virginalis* individuals in each stage that had refuge and were shielded from predation. Habitat complexity was incorporated into the model by increasing refuge in 10% increments, starting with small individuals and gradually adding refuge for medium and large individuals. When 40% of the small individuals had refuge, 10% increments of refuge were added for the medium individuals. When 40% of medium individuals had refuge, 10% increments in refuge were added for the large individuals, and so on. Scenario continuation stopped when 100% of small individuals had refuge. The resulting scenarios (0–11; Table S2) were divided into low, medium, and high habitat complexities. In real-life invaded locations, habitat complexity can represent an IPM compound of removing sediment, large rocks, and flora, thereby reducing habitat complexity.

##### Culling

IPM could include the removal of invaders, but trapping alone is insufficient to extirpate *P. virginalis*, as it reproduces at sizes much smaller than can be easily trapped (Hossain, et al., 2019; Dobrović et al., 2021). Thus, the culling scenarios were set to an individual removal success of 30–50% for large individuals and 0–15% for medium individuals, drawn from a normal distribution, accounting for better and worse trapping results, assuming monthly trapping efforts. Small individuals are never trapped. Culling was added to the scenarios (as previously detailed in Table S2), with Scenario 0 representing IPM by culling alone. Thus, addition of culling to the model predicts the effect of a three-component IPM (habitat complexity, biocontrol, and culling) on a *P. virginalis* population.

##### Early intervention

Assuming an invasion starting with 10 medium individuals, we added a simulation to the model that predicts how early intervention would affect the extirpation probability across the different scenarios with the three components of the IPM detailed above. The intervention was set to begin when the population reached K/10 (∼160 individuals), and continued for the remaining time steps up to 60 months. To avoid inflating λ with the initial population growth prior to the intervention, λ was calculated from the moment the intervention began.

### 2.4 Statistical analysis

All analyses were performed using R software, version 4.3.3 (R Core Team, 2024). *P* < 0.05 was considered statistically significant.

#### 2.4.1 Predation experiment

Using time-to-event data, we evaluated changes in the mortality of *P. virginalis*. The Cox proportional hazards model (Hosmer et al., 2008) was used with treatment (control = 0, predator = 1) as a covariate; the “Survival” and “Survminer” packages (Fox & Weisberg, 2011) were used, as described previously (Savaya-Alkalay, Ovadia, et al., 2018; Moscovitz et al., 2026). Due to little to no death events in the control tanks, mean survival of the control *P. virginalis* could not be calculated with the above packages, and the “servRM2” package was therefore used (Uno et al., 2022). To control for repeated measurements within the same tank and by the same predator, we used a robust variance estimator grouped by tank, clustering tank ID (Lin & Wei, 1989). Kaplan-Meier curves were plotted to depict prey survival in the presence of a predator, using the Gehan-Breslow test. An identical analysis was done for the POC (Supporting Information, Section 1).

Using time-to-event data, we estimated the handling times and encounter rates of *M. rosenbergii* feeding on *P. virginalis* with the linearized form of the random predator equation presented above (Ovadia et al., 2001), using the “hglm” package (Alam et al., 2019). To control for repeated measurements on the same individual predators, predator ID was included as a random factor in the statistical model (1|PredID).

#### 2.4.2 Size gradient predation 1:1 experiment

The propensity of mortality due to predation, the binomial response variable, was assessed using a binomial mixed-effects model with the mass ratio of *M. rosenbergii* over *P. virginalis* as an explanatory variable, and the experimental block as a random factor, i.e., random intercept model (Death event ∼ mass ratio + (1|Block)). The analysis was performed with the “lme4” package (Bates et al., 2015).

## 3 Results

### 3.1 Predation experiment

Based on the POC experiment demonstrating predation (Supporting Information, Section 1, and Video S1.mp4), the Cox proportional hazard model (whole model statistics: Wald test = 70.43, DF = 1, *P* < 0.001) indicated that *P. virginalis* mortality rate was 77-fold higher in the presence of the *M. rosenbergii* predator (N = 30, e^β^ = 76.98, z = 8.392, *P* < 0.001; Figure 1, Table S3) compared to the control (no predator) tanks (N = 14, e^-β^ = 0.0129, z = 8.392, *P* < 0.001), establishing the ability of *M. rosenbergii* to eliminate small *P. virginalis* in less than a week under laboratory conditions. Three death events (3/70) of *P. virginalis* individuals in the control tanks indicated possible cannibalism, as at least one such event was recorded after a molting event. However, when *P. virginalis* were of similar size, cannibalism did not seem to be a major cause of mortality. Mean (± 1 SE) survival time of *P. virginalis* in the presence of an *M. rosenbergii* predator was 41.10 ± 3.11 h, while in the control tanks it was 163.47 ± 2.82 h (Figure 1).

**FIGURE 1.**
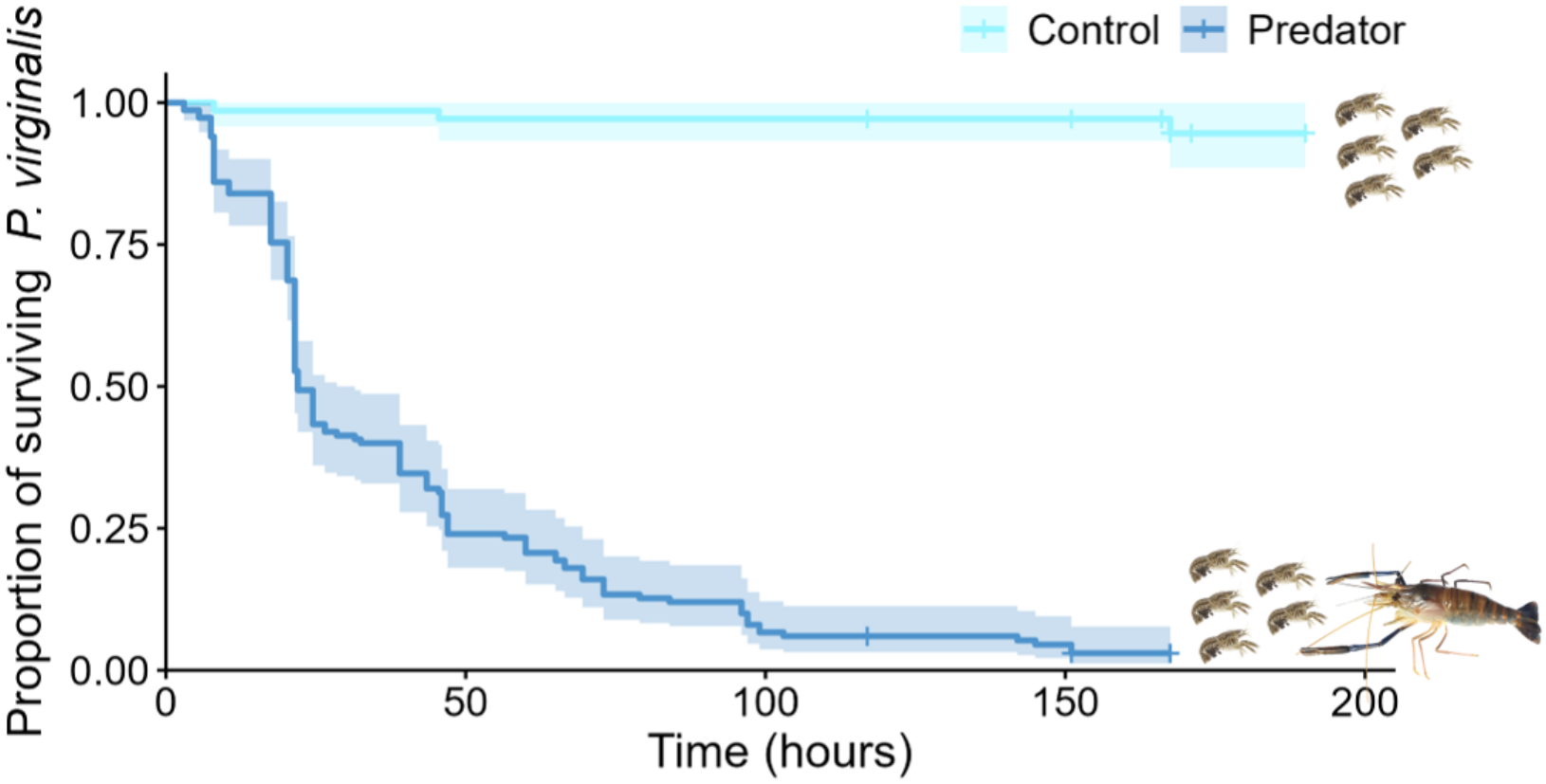
Kaplan-Meier plot of small *P. virginalis* survival with (dark blue) and without *M. rosenbergii* predator (light blue), showing 95% CI; + signs represent surviving *P. virginalis* at the end of the experiment.

Since most *P. virginalis* were predated during the first 100 h (Figure 1), total time (*t*) was limited accordingly to avoid skewing of the foraging traits. The handling time *h* of *M. rosenbergii* feeding on *P. virginalis* was calculated to be (estimate ± 1 SE) 6.78 ± 0.32 h (t*_df_* = 21.37*_110_*, *P* < 0.001), and the encounter rate *a* was calculated to be 0.672 ± 0.13 1/h (t*_df_* = 11.44*_110_*, *P* < 0.001).

### 3.2 Size gradient predation 1:1 experiment

Predation was unidirectional: **only *M. rosenbergii* predated on *P. virginalis***, but never vice versa (Figure 2, Table S4). Notably, even when *P. virginalis* was much larger than *M. rosenbergii*, ***M. rosenbergii* was never predated by *P. virginalis*** (Table S4). When *M. rosenbergii* held the mass advantage, the probability of *P. virginalis* mortality increased significantly (mass ratio: β = 1.371 ± 0.417 SE, *P* = 0.001, Table S5, Figure 3); for every one-unit increase in the mass ratio of *M. rosenbergii* relative to *P. virginalis*, the odds of *P. virginalis* death due to predation increased by a factor of 3.94 (odds ratio = 3.94, 95% CI: 1.73–8.93; Table S5). Predation rates rose with increasing mass ratio when *M. rosenbergii* held the size advantage: 50% for MrM|PvS, 62.5% for MrL|PvM, and 100% for MrL|PvS and MrF|PvS combinations (Table S4). The 50% mortality threshold (X₅₀) corresponded to a mass ratio of 2.79 (Figure 2). When *M. rosenbergii* was smaller than *P. virginalis* (mass ratio near 0), predation probability was low (intercept: β = −3.829 ± 1.037 SE, *P* < 0.001; Figure 2, Table S5), though few predation events were still observed in MrS|PvM and MrM|PvL combinations (12.5% each). No predation occurred when individuals were matched in medium- or large-size categories (MrM|PvM and MrL|PvL, 0%), but 28.5% predation was recorded when both were small (MrS|PvS), suggesting that absolute body size may modulate vulnerability independently of relative mass at the smallest size classes (Table S5). The random effect of experimental block accounted for relatively little variance (intercept variance = 0.332, SD = 0.576; Table S5). In the control tanks, only one incidental mortality was recorded (a medium *M. rosenbergii*, following molting).

**FIGURE 2.**
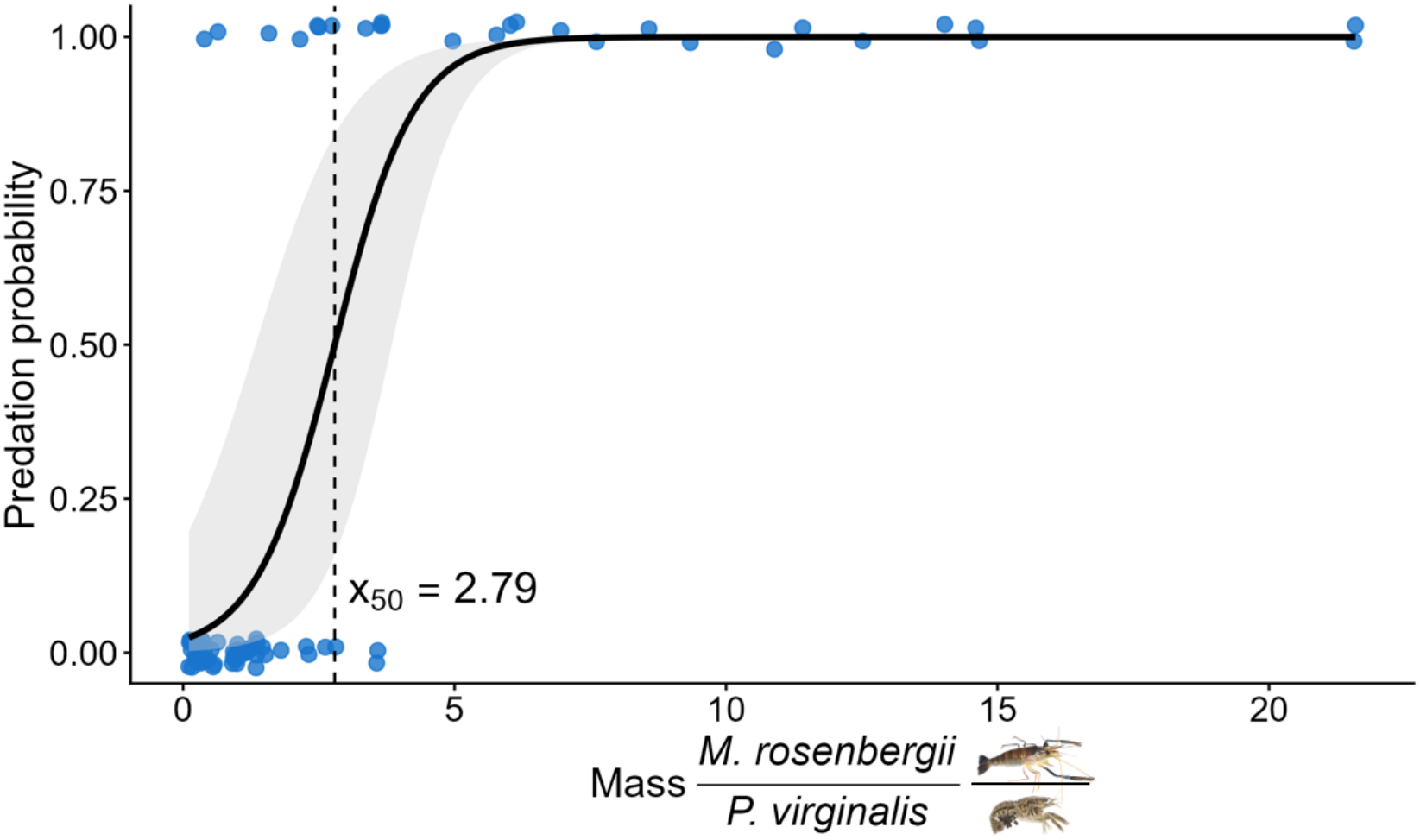
Binomial logistic regression demonstrating the death probability of *P. virginalis* as a function of the mass ratio between *M. rosenbergii* over *P. virginalis*. The X_50_ line marks the >50% odds of death threshold in mass ratio, which is 2.79 to the *M. rosenbergii* advantage.

**FIGURE 3.**
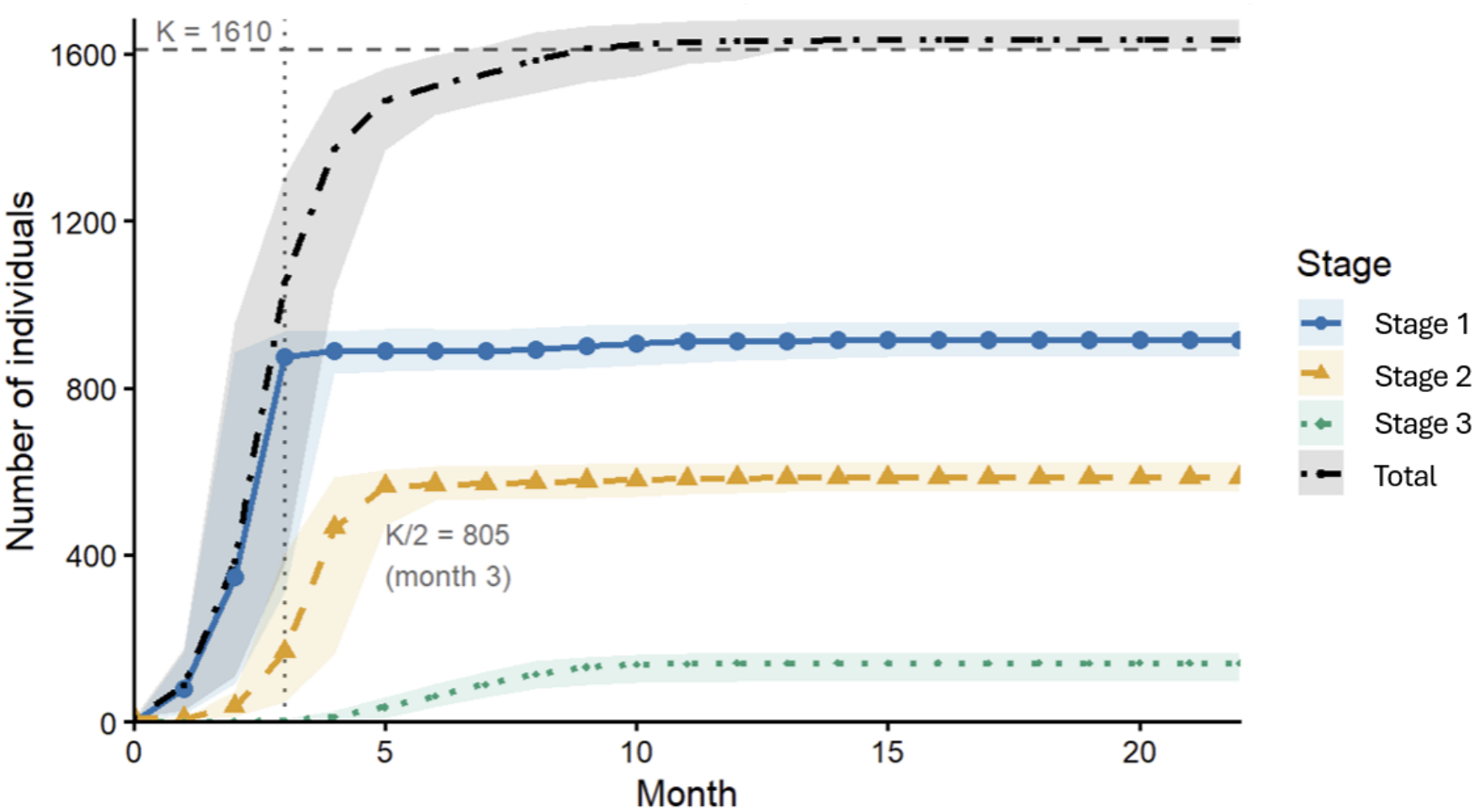
*P. virginalis* population establishment trajectory with density dependence and an initial population of 10 medium individuals.

### 3.4 Model projections

From the Lefkovitch matrix, the finite monthly population growth rate was λ = 2.566. Stable stage distribution was 81.4% for Stage 1 (∼small size grade), 17.9% for Stage 2 (∼medium size grade), and 0.59% for Stage 3 (∼large size grade), for a population with no density dependence. The sensitivity matrix (Table S6) indicated that, among the biologically viable transitions, advancing from Stage 1 to Stage 2 had the greatest impact on λ (2.34), followed by advancing from Stage 2 to Stage 3 (1.40). When normalized, the elasticity values (Table S6) indicated that growth from Stage 1 to Stage 2 made the greatest contribution to λ (35.86%), followed by Stage 2 fecundity (33%), and then by remaining in Stage 2 (15.8%). These results indicate that targeting mainly Stage 1 and Stage 2 groups (small and medium individuals) would be the most beneficial for reducing the population over time.

### 3.5 Invasion dynamics

The invasion trajectory of an initial population of 10 medium *P. virginalis* predicted that the population would reach its maximal growth rate at N = K/2 after three months, and would reach K by 11 months (Figure 3). During the first six months, at the exponential phase and before the population size reached K, λ averaged 9.12 ± 4.64, 4.93 ± 2.18, 2.93 ± 1.46, 1.5 ± 0.549, and 1.03 ± 0.052, respectively, and thereafter gradually stabilized at 1. Over 20 months, the mean λ was 1.7491 ± 0.1973 (range: 1.2749–2.7785).

### 3.6 Habitat complexity, predation, and culling

For all scenarios and treatments where predators were present (scenarios 1–11), reductions in the *P. virginalis* population were predicted, λ < 1 (Figure S2A, Figure S3). With predator IPM, the population was stable and remained below K by the end of the 60-month period (Figure S3). An increase in refuge increased the stable population size.

When culling was added to the IPM, λ decreased more severely when habitat complexity was low (only small *P. virginalis* had refuge), ranging from 0.1936–0.8950 (Figure S2A), corresponding to an 80.64–10.5% reduction in population size per time step, respectively (Figure S3). Once habitat complexity provided refuge for medium individuals (Scenarios 5–11), λ was just under 1 (≥ 0.97 but < 1; Table S7, Figure S2A), and extirpation probabilities were predicted to be 0 (Table S7, Figure 4A).

**FIGURE 4.**
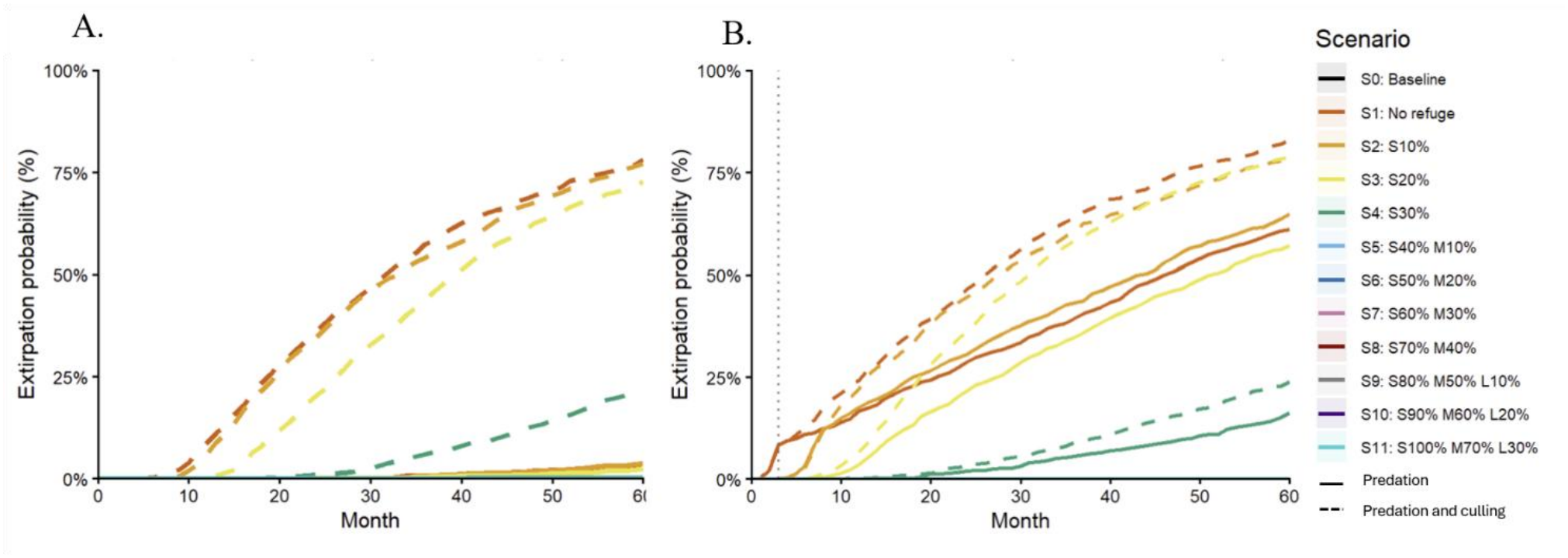
Change in extirpation probability (%) over time, by habitat complexity scenario (colors; S0–S11), predation treatment (solid lines), and predation and culling treatment (dashed lines), for: (A) an established *P. virginalis* population and (B) an early intervention starting when the *P. virginalis* population was detected at K/10 (N = 161 individuals) – marked by the vertical dotted line representing the median month of detection and intervention. In the legend, abbreviations represent S*x* for Scenario *x*, % refers to refuge percentage for small (S%), medium (M%), and large (L%) *P. virginalis* individuals.

The effect of predation-only IPM on λ differed from that of predation-and-culling IPM in the low-habitat-complexity scenarios (Scenarios 1–4, Figure S2A, Table S7), when only small individuals had refuge. For IPM with predation alone, λ decreased to 0.895–0.9665, corresponding to a 10.5–3.35% reduction in population size per time step, and a 3.3–0.3% extirpation probability was predicted over time (Table S7, Figure 4A). When culling was added, λ ranged from 0.1936 to 0.7523, corresponding to a monthly population reduction of 80.64–24.77% and predicted higher extirpation probabilities of 78.1–21.1%, respectively, over time (Table S7, Figure 4A).

Notably, for Scenario 1 (no refuge) and Scenario 2 (10% of Stage 1, small individuals have refuge) similar λ and extirpation probabilities were predicted within each IPM treatment (Table S7, Figures 4A, S2A): for the predation only IPM, λ was predicted to be 0.895 and 0.911, and extirpation probability to be 3.3% and 3.7%, respectively; for the predation and culling IPM, λ was predicted to be 0.1936 and 0.2069, and extirpation probability 78.1% and 77.1%, respectively. Since Scenario 1 is ecologically implausible, because it provides no refuge, these predictions imply that if local management could reduce habitat complexity to the point that only a few small individuals have refuge, this might be enough to produce the desired results. Furthermore, including culling in the IPM predicts a higher probability of extirpation than excluding it.

Over time, predation-only IPM for 60 months kept the population stable but did not predict a population reduction to 0 (Figure S3A), as indicated by the very low extirpation probability (<3.7%; Table S7), as depicted above. Predation and culling IPM predicted extirpation in less than 10 months for Scenario 1 (no refuge), 15 months for Scenario 2 (10% small individuals have refuge), and 40 months for Scenario 3 (20% small individuals have refuge) (Figure S3B). Predation and culling IPM for Scenario 4 (30% of small individuals have refuge), did not predict complete population reduction to 0 by 60 months, as depicted above by the low extirpation probability (21.1%, Table S7). When habitat complexity was increased, namely, as in Scenarios 5–11, population reduction to 0 or extirpation by 60 months was not predicted (Table S7, Figure 4A). Culling alone predicted a very small population size reduction of less than 1% (Scenario 0, C, λ = 0.9981; Table S7) and an extirpation probability of 0 (Figure S3B). Nonetheless, culling alone predicts a stable reduction in population abundance to 1450 on average, equivalent to an overall 7% reduction over 60 months.

When comparing predation alone (Figure S3A) to culling alone (Figure S3B, Scenario 0) to culling and predation (Figure S3B), the IPM predicts the greatest extirpation probability and population abundance reduction for the combination of habitat complexity reduction, predation, and culling (Figure 4A, Table S7). The above predictions highlight the importance of including all three in the IPM strategy to provide a chance of extirpating an invasive *P. virginalis* population.

### 3.7 Early intervention – when the *P. virginalis* population reaches N = K/10

Early intervention – before population establishment – is often recommended for the extirpation of invasive species. We thus examined the consequences of such an early intervention for an IPM strategy, including predation and predation with culling, when the initial population abundance was N0 = 10 medium individuals (as detailed in Section 2.3.2) for habitat complexity Scenarios 0–11. For scenarios 5–11, extirpation probabilities remained 0, and no major difference was predicted in λ. For Scenarios 1–4, where small individuals had up to 30% refuge, early intervention increased the probability of extirpation within each scenario and treatment compared with late intervention (Figure 4).

Predation-only IPM predicted <3.7% extirpation probability (Figure 4A) for late intervention, but predicted 61.1–16.1% extirpation probability for early intervention (in order with respect to Scenario order 1–4) (Figure 4B). That corresponds to a respective 57.4–15.8% increase in extirpation probability due to early intervention alone. The above pattern is also evident in the comparison of λ between early and late intervention (Figure S2). Early predation-only IPM for Scenarios 1–3 λ was about 60% lower, and for Scenario 4 λ was about 20% lower than late intervention.

Predation and culling IPM predicted slightly higher extirpation probabilities for early vs. late intervention. The same extirpation probabilities (i.e., 75% for Scenario 1) were reached about 10 months earlier for early intervention (Figure 4). Late predation and culling IPM predicted 78.1–21.1% extirpation probabilities (Figure 4A), while early intervention predicted 82.8–23.8% extirpation probabilities (in order with respect to Scenario order 1–4) (Figure 4B). That corresponds to a respective 4.7–2.7% increase in extirpation probability due to early intervention alone. In a similar pattern for Scenarios 1–4, λ was only slightly lower for early intervention compared to late intervention (Figure S2).

Early intervention of culling alone (Scenario 0), did not improve the probability of extirpation, which remained at 0% (Figure 4B). In conclusion, for the low habitat complexity scenarios, early intervention increased extirpation probabilities for any IPM, but the greatest increase in extirpation probability was for predation-only IPM (Figure 4).

## 4 DISCUSSION

This research demonstrates for the first time the potential of *M. rosenbergii* biocontrol of small and medium *P. virginalis* via predation under laboratory conditions, as a possible IPM approach in isolated locations. A striking, novel finding was that predation was unidirectional; *P. virginalis* never predated on *M. rosenbergii*, even when it had a size advantage. Plugging the handling time and encounter rate from the predation experiments into a modeled isolated population of *P. virginalis* suggests that, although not extirpating the *P. virginalis* population, *M. rosenbergii* could supress the invading *P. virginalis* population size. Our model predicted that early intervention could increase extirpation probabilities for predation IPM in low-complexity environments and stressed the importance of early detection and action against *P. virginalis*.

### 4.1 Biocontrol potential

When *P. virginalis* were small, the handling time was short, and the encounter rate was low, indicating that *M. rosenbergii* could be a successful biocontrol agent against small *P. virginalis*. Previous biocontrol efforts using *M. rosenbergii* against snails showed that, due to the size selectivity the predator exhibits, both small and large *M. rosenbergii* had promising potential in eradicating varied-sized snails in the field (Savaya-Alkalay, Ovadia, et al., 2018; Savaya et al., 2020).

Furthermore, *M. rosenbergii* was never predated, even when individuals were smaller than *P. virginalis* individuals, contrasting with the results of 1:1 experiments of *P. virginalis* vs. other crayfish, in which *P. virginalis* was reported to dominate [(Hossain et al., 2018, 2019, 2020) and references within]. However, there was an observed size-category limit to same-size predation: *M. rosenbergii* did not predate on *P. virginalis* when both were large or medium. But when both were small, *M. rosenbergii* predated on *P. virginalis* in a quarter of the trials. These are novel, encouraging results for IPM purposes, since the stocking size of *M. rosenbergii* could be small (equivalent to a 60-day nursery size) and thus cheaper (compared to adult prawns), while providing biocontrol services without compromising the biocontrol agent through reverse predation by *P. virginalis*.

Field experiments are needed to establish the suitability of *M. rosenbergii* biocontrol, as our laboratory experiments were performed in the least-complex environment, which does not imitate most invaded locations (Pârvulescu et al., 2017; Dobrović et al., 2021; Yanai et al., 2024; Buřič et al., 2025). It is expected that, in the field, attack rates would be lower due to refuge opportunities and possibly alternative prey that are easier to subdue or more abundant (Van Baalen et al., 2001). Such interactions should be studied specifically for each invaded location considering its biodiversity and weighed against the severity of *P. virginalis* invasion. Biocontrol intervention should be considered only when the risk is significantly lower than the benefit.

### 4.2 IPM model

Biocontrol alone might not be the ultimate solution, as 100% eradication of the target species cannot be guaranteed solely by predation. Thus, our model explored an integrated approach in the field. Capturing with nets and baited traps (Gherardi et al., 2011; Dobrović et al., 2021) is often used in *P. virginalis* research, but it is limited to larger individuals, while *M. rosenbergii* is most effective against smaller individuals. Thus, IPM using monosex *M. rosenbergii* against the smaller *P. virginalis*, combined with traps against the larger, could be effective.

Our model indicated that higher extirpation probabilities require substantial effort over a relatively long time: a three-pronged IPM, maintaining *M. rosenbergii* biocontrol, monthly culling of large individuals, and reducing the habitat complexity so that up to 20% of the small *P. virginalis* have refuge from the predators, predicted a 75% extirpation probability. Such IPM required about 10 months effort for the 10% small individual refuge scenario and about 40 months (3.5 years!) for the 20% small individual refuge scenario. Not every conservation body would have the workforce or the budget for such long interventions.

Nonetheless, biocontrol intervention alone – unlike culling alone – was predicted to be sufficient to suppress the *P. virginalis* population and prevent its growth. Our model predictions agree with the conclusions of a study attempting *P. virginalis* eradication in an isolated pond, which found that early action, reduction of habitat complexity, culling, predator introduction, and even poisoning were insufficient for eradication, as the population showed signs of rehabilitation (Pârvulescu et al., 2017; Dobrović et al., 2021; Yanai et al., 2024; Buřič et al., 2025). However, the treatment seemed to prevent further spread to neighboring water bodies. Similarly, a global review of extensive, years-long attempts at invasive crayfish eradication indicated that IPM reduced the invasive populations’ abundance but did not achieve complete eradication (Gherardi et al., 2011; Dobrović et al., 2021).

Nonetheless, as the model predicted, *M. rosenbergii* predation IPM could be a sustainable, relatively low-cost and low-manual-effort solution for *P. virginalis* suppression, which can be maintained for as long as required. Therefore, testing monosex *M. rosenbergii* suppression of *P. virginalis* in the field could validate the model predictions.

### 4.4 Model limitations

Our model has some limitations: the density dependence was likely an overshoot relative to a feral population; did not change with habitat complexity; and relied on our lab-reared population, which was grown at 27 °C, a higher temperature than expected in invaded locations in Europe. Future modeling efforts should ideally be based on wild *P. virginalis* population parameters, such as density dependence in differing habitat complexities, or on populations reared at colder temperatures. From the predator’s perspective, the tropical *M. rosenbergii* is expected to engage less in predation when temperatures are below 20 °C (New et al., 2009; Silva-oliveira et al., 2011). Thus, *M. rosenbergii* biocontrol could be beneficial for warmer climates (>20 °C), or tested as a seasonal IPM. Suitability would depend on the focal invaded site’s specific temperature range.

Nonetheless, this model is a first attempt at constructing a stage-matrix model for *P. virginalis*, which can now be tested further using population parameters from laboratory-reared or wild-monitored *P. virginalis*. Such life-cycle information would benefit *P. virginalis* researchers, biosecurity officers, and conservation managers applying model-based decision-making and risk assessment prior to local IPM implementation.

### 4.5 Monosex biocontrol significance and responsible implementation

It is important to acknowledge the risks of the biocontrol agent. *M. rosenbergii* has a considerable invasiveness potential in warmer regions of the world (Silva-oliveira et al., 2011; Oliveira and Santos, 2021; Muniz et al., 2026). However, implementing and utilizing biological borders could counteract that potential. First, using monosex populations (Levy et al., 2017; Savaya-Alkalay, Ndao, et al., 2018; Wahl et al., 2023) in locations where *M. rosenbergii* or *Macrobrachium* relatives are not already present. Commercial monosex *M. rosenbergii* lines have been proven Z-free or W-free for dozens of generations (Shpak et al., 2017; Molcho et al., 2020; Wahl et al., 2025), with no reported invasions in non-target locations. Monosex *M. rosenbergii* were proven safe for biocontrol in different locations in Africa where other *Macrobrachium* species are present (Savaya-Alkalay, Ndao, et al., 2018b; Hoover et al., 2019). Second, utilizing *M. rosenbergii* temperature survival barrier mentioned above, since most European freshwaters fall below the 20 °C threshold during the winter, limiting the biocontrol agent to summer. Third, since *M. rosenbergii* is catadromous (New, 2002), it can be utilized against *P. virginalis* in invaded locations that do not connect to the sea. In the future, sterile lines of any biocontrol agent, including *M. rosenbergii*, would be the safest solution, and could also be useful in locations where the biocontrol agent is present. Indeed, there are some risks to introducing biocontrol agents. Monosex *M. rosenbergii*, vs. alternative measures, vs. taking no action at all should be weighed by local conservation managers against the benefits for every invaded location.

### 4.6 Battling invasive species – urgently required prevention efforts

For early intervention against not-yet established *P. virginalis* populations in low-complexity environments, the model predicts that predation alone could provide high extirpation probabilities (up to 61%), most probably due to the absence of large individuals, which are safe from predation but contribute greatly to the population size; whereas when the population is established, predation alone does not suffice. However, for low habitat complexity, early or late predation and culling IPM intervention did not greatly change the extirpation probabilities. Considering that biocontrol is a low-cost, low-effort option compared to trapping efforts, from a management perspective, early predation IPM intervention could be beneficial for reducing overall costs and manpower, while providing both considerable extirpation probabilities and population suppression of *P. virginalis*. Furthermore, the very fast *P. virginalis* invasion predicted by our model (and supported by the many studies cited above), emphasizes that early intervention could decrease the chances of the population establishment.

Even so, the best approach for handling invasive species –terrestrial, airborne or aquatic – is prevention (Gherardi et al., 2011; Rossi et al., 2017; Büyüktahtakın & Haight, 2018). The spread of *P. virginalis* in Central Europe, its “birthplace,” could be deemed inevitable, but its spread to distant regions globally could only have happened through intentional human activity (Chucholl & Wendler, 2017; Pârvulescu et al., 2017; Buřič et al., 2025). Biosecurity is breached constantly, not necessarily due to bad intentions, but ignorance, and could be prevented if biosecurity regulations and educational efforts were stronger (Genovesi, 2007; Gherardi et al., 2011). Some invasions of non-parthenogenetic species have been widely researched, and suggested solutions include, for example, spreading sterile mosquitoes to compete with reproductive individuals (Papathanos et al., 2018), or spreading nematodes or wasps as natural enemies (Poland & Rassati, 2019; Azmi et al., 2022). However, parthenogenic species pose a special threat, as a single individual can re-establish the population. Thus, it seems that no solution – from biocontrol to habitat destruction – could ensure the eradication of *P. virginalis* (Gherardi et al., 2011). Our suggested solution should be tested, then safely used, to keep *P. virginalis* populations small and stable with the aim to prevent further spontaneous spread of the species to new locations. In parallel to IPM, sociological, educational, and biosecurity approaches should be instituted to prevent the next invasion.

## Acknowledgements

We thank Dr. Rivka Manor, Dr. Melody Wahl, Ms. Adva Mori, Ms. Hanin Wattad, and Ms. Ofir Gidron for their support in the laboratory and research; Mr. Ayal Moshe Green for assisting in the collection of parts of the data; Mr. Roni Yehuda for tending to the animals in our research facilities; Mr. Oran Zimand for delivering animals; Dor aquaculture station team for supplying the prawns that made this research possible. We thank Dr. Dana Milstein for the meaningful discussion and constructive comments which contributed to the improvement of this document. We thank the three anonymous reviewers who have commented on the parts of this work submitted as part of S.M. PhD thesis, and significantly improved the quality of this work. We thank the Goldman Sonnenfeldt School of Sustainability and Climate Change for supporting parts of this work (to S.M. and N.A.).

## CRediT author contribution

Sharon Moscovitz: conceptualization, methodology, formal analysis, investigation, data curation, writing – original draft, visualization. Shai Avraham Shaked: investigation, data curation, writing – review and editing. Noa Asculai: investigation. Mor Kishner: investigation. Hanoch Glassner: investigation, resources. Eliahu David Aflalo: methodology, resources, and editing. Ofer Ovadia: Conceptualization, methodology, formal analysis, resources, writing – review and editing, supervision. Amir Sagi: Conceptualization, methodology, resources, writing – review and editing, supervision.

## AI statement

In this article, we used ChatGPT to refine coding in R, search for relevant academic work related to this paper, review published papers, generate abstract drafts, and create the graphical abstract cartoon. We used Perplexity and Claud AI to search for relevant academic work related to this paper and review published papers. Claude AI was used to generate, via “vibe coding”, and refine code in R. After using this tool/service, the author(s) reviewed and edited the content as needed and take full responsibility for the content of the publication.

