## Supplemental Information for "Monosex *Macrobrachium rosenbergii* prawns for biocontrol of invasive parthenogenic *Procambarus virginalis* marbled crayfish: potential and predictions"

Correspondence:

Amir Sagi, Email: [sagia@bgu.ac.il](mailto:sagia@bgu.ac.il) & Ofer Ovadia, Email: [oferovad@bgu.ac.il](mailto:oferovad@bgu.ac.il)

### 1 | Proof of concept (POC)

#### 1.1 | Methods

Length was used to estimate the size category. A female *M. rosenbergii,* 12.46 ± 0.33 (mean ± 1SD) cm total length (TL, rostrum to end of tail), was placed with five medium *P. virginalis* of approximately 5 cm total length in a 100-L aquarium with an external filter. This experimental design was repeated six times, giving a total of seven aquaria, including a control (no predator) tank, and lasted seven days.

#### 1.2 | Results

A Cox proportional hazard model (whole model statistics: Wald test = 94.97, DF = 1, *P* < 0.001) indicated that *P. virginalis* mortality rate was 4.4-fold higher in the presence of the *M. rosenbergii* predator (e^β^ = 4.406, z = 9.745, *P* < 0.001) (Figure S1, Table S1). In the control tank, small individuals had a 60% survival rate, while in the predator tanks only a 3.3% survival rate was recorded. Even though there appears to have been cannibalism in the control tank (Figure S1), the presence of the predator significantly reduced *P. virginalis* survival. Video S1 shows that *M. rosenbergii* perused, caught, and fully predated on *P. virginalis*.

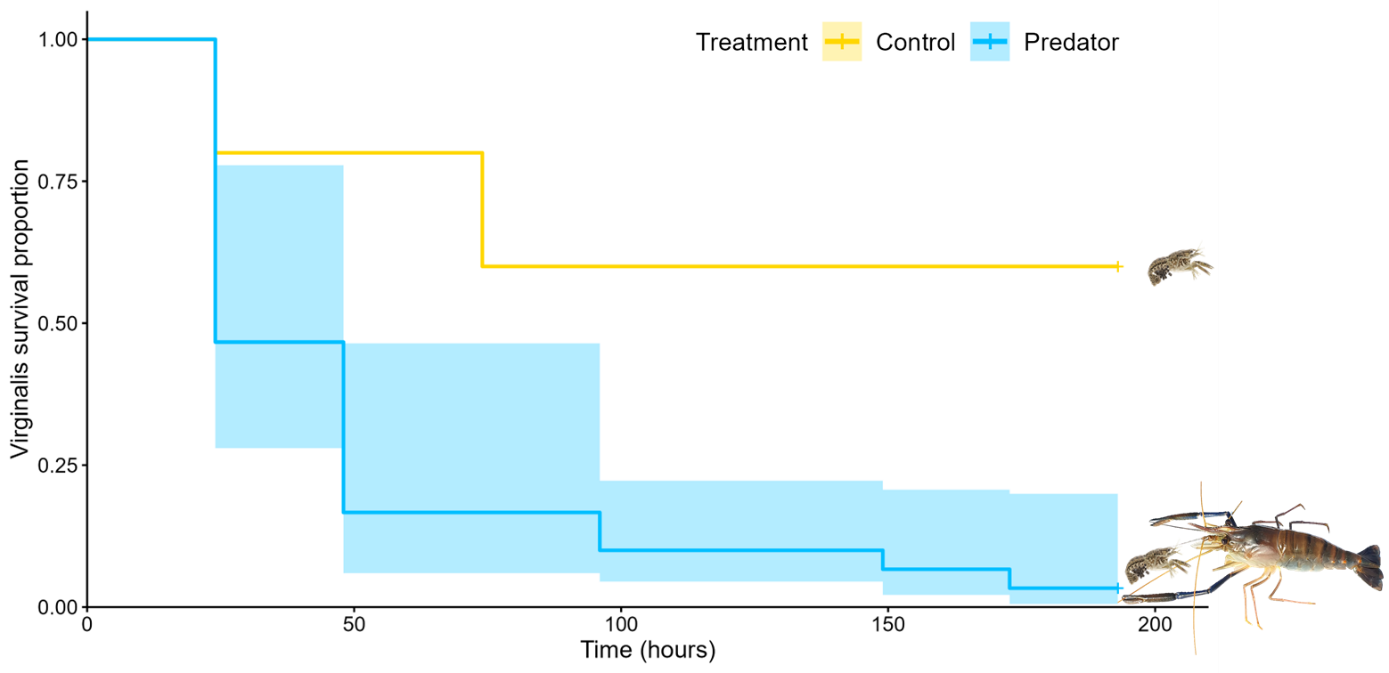

#### Figure S1: Kaplan-Meyer plot of small *P. virginalis* survival POC with and without *M. rosenbergii* predator. Yellow indicates small *P. virginalis* survival in control tank (without predator), blue represents small *P. virginalis* survival with *M. rosenbergii* predator.

### Table S1: Results of the Cox proportional hazards statistical analysis for small *P. virginalis* predation POC, including the variable of predator presence in the tanks.

| **Whole model statistics:** n=35, number of death events = 31  Wald test = 94.97, df = 1, p **< 0.001**  Robustness = 1.8, p=0.2 | | | | | |
| --- | --- | --- | --- | --- | --- |
| **Parameter** | **coef** | **Exp(coef)** | **Robust SE** | **Z** | ***P* value** |
| Predator presence | 1.4830 | 4.4061 | 0.1522 | 9.745 | **< 0.001** |

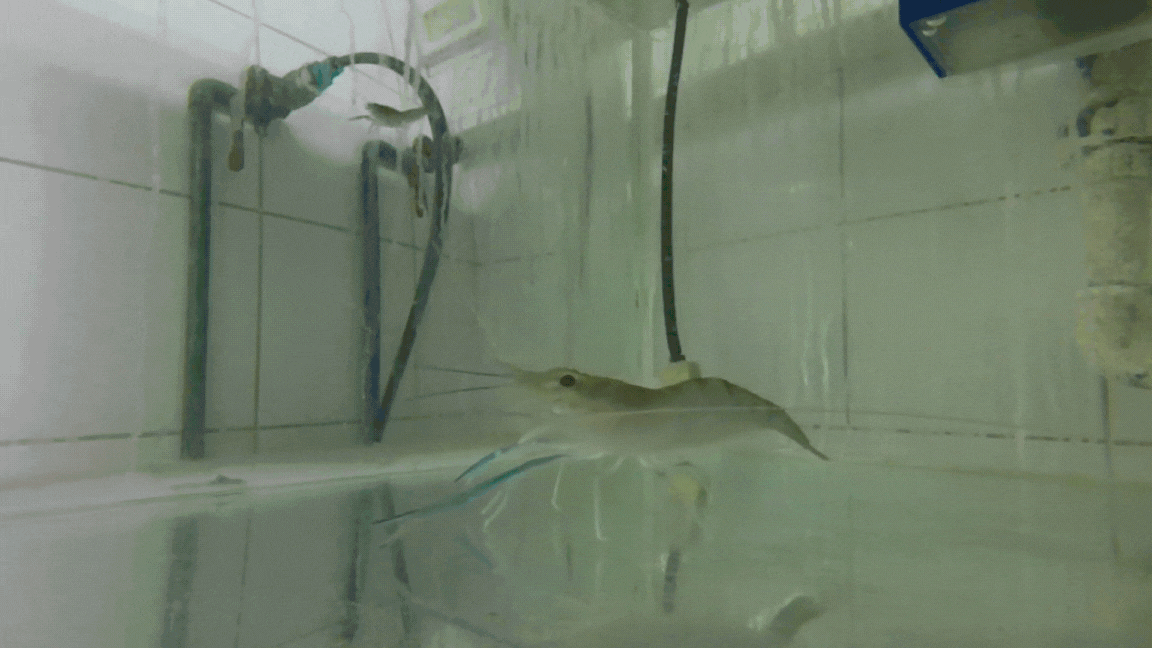

### Video S1: Video S1 was taken using a GoPro Hero8 camera in the tank, and a Samsung Galaxy phone from outside the tank. The video shows an edit combining the videos from the phone and GoPro. There is no time-lapse or time manipulation on the video. Video S1 shows a large female *M. rosenbergii* actively pursuing, chasing, catching and subduing a small *P. virginalis*. After catching with its claws, *M. rosenbergii* secures *P. virginalis* close to its mouth parts and predates on it. The video cuts to later during the predation when the entire cephalothorax has been consumed by *M. rosenbergii*.

### 2 | Model for Isolated systems - methods

#### 2.1 | Life history traits of *P. virginalis*

Data on *P. virginalis* were compiled from the literature and our lab-grown population. There is consensus that growth and reproduction are functions of temperature (Seitz *et al.*, 2005; Vogt, 2015, 2021). While our lab-reared population was grown at 27 ºC due to logistical constraints, most lab-reared populations are grown at around 20 ºC, which has been shown to be optimal for *P. virginalis* reproduction. We thus acknowledge that, under different conditions, the values calculated from our lab-reared population may differ.

*P. virginalis* are omnivores and environmental engineers, meaning they can alter habitat conditions in the water body, affecting other species as well as abiotic conditions by sifting through the sediment and causing turbidity, which can, in turn, also affect small organisms in the waterbody (Liptak *et al.*, 2019; van Kuijk *et al.*, 2021). This species is highly resilient, with a wide temperature tolerance range of 8–30 °C and an optimal growth range of 18–25 °C (Hossain *et al.*, 2019; Hossain, Kouba and Buřič, 2019). It can burrow up to half a meter deep and can migrate during rainy periods, surviving for extended periods in moist conditions.

For *P. virginalis*, most life history trait literature focuses on the early stages, from egg to juvenile (Vogt & Tolley, 2004; Vogt, Tolley & Scholtz, 2004; Hossain *et al.*, 2018; Guo *et al.*, 2019), and divides the stages into as many as seven juvenile stages until sexual maturity. For the purposes of this study, examining the population response to predation pressure, all juvenile stages, from hatchling to independent juvenile, are aggregated in Stage 1. The stage 1, corresponding to the small size category, duration is between 4–10 weeks (Vogt & Tolley, 2004; Vogt, Tolley & Scholtz, 2004; Hossain *et al.*, 2018; Kouba *et al.*, 2021), or 1-2.5 months; Stage 2, corresponding to medium size category, from freelancing juvenile to first reproduction, takes 25–36 weeks (Vogt, Tolley & Scholtz, 2004; Vogt, 2015; Kouba *et al.*, 2021), or 6–9 months; and Stage 3, corresponding to the large size category, comprising experienced reproducers, are 3–4 years or 36–48 months (Vogt, Tolley & Scholtz, 2004; Vogt, 2010; Vogt *et al.*, 2019; Dobrović *et al.*, 2021). To capture Stage 1 onwards, we chose a one-month time step for the model.

##### Body size, body size at sexual maturity, and egg counts

Vogt (2015) reported sexual maturity of lab-reared *P. virginalis* as early as 250 days old, with a body size (averaged at 2.5 g) twice as large as an identically aged female *Procambarus fallax*, while their largest specimen was reported as large as 10.3 cm in total body length (TL), weighing 30.1 g. In the wild, the largest reported individual was 32 g, three times larger than the largest recorded for wild *P. fallax*, among 1084 *P. virginalis* measured, as summarized in the same paper. Hossain (2019) recorded 42.8 ± 10.8 (31.5–73.5) mm total length at first reproduction with a mean fecundity of 89.72 ± 56.9 (22–349) eggs (Hossain, Kouba & Buřič, 2019), when repeated reproduction (and growth) increased clutch size. The largest clutch reported was 731 eggs, compared with the largest reported *P. fallax* clutch in the wild, 130 eggs (Vogt *et al.*, 2015). Time to hatching was reported to range between 20 and 42 days (Hossain *et al.*, 2018). Based on a Croatian wild population, an average of 248 ± 85.7 (mean ± 1 SE) eggs would hatch to 148 ± 21.18 juveniles (Dobrović *et al.*, 2021), resulting in a 59.6% probability of advancing from egg to juvenile stage (which could also be depicted as S_ej_ = 0.57). The number of eggs and hatched juveniles were significantly correlated with mother body weight, with rank-order correlation coefficients of 0.42 and 0.52, respectively (Dobrović *et al.*, 2021).

##### Reproduction and reproductive cycles

With relation to this study's definition of stages, sexually mature individuals can be divided into first-spawners (Stage 2), which reportedly have lower fecundity, between 50–90 eggs (Vogt & Tolley, 2004; Hossain, Kouba & Buřič, 2019) compared to experienced spawners (Stage 3), whose fecundity range is between 150–500 (Vogt & Tolley, 2004; Vogt, Tolley & Scholtz, 2004; Hossain, Kouba & Buřič, 2019; Dobrović *et al.*, 2021), when there are records of over 700 eggs (Vogt *et al.*, 2019) as a maximum range; in any case, the number of eggs depended on the mother's size. The average survival from eggs to juveniles is reportedly almost 60% [59.6%, (Dobrović *et al.*, 2021)].

Reproductive cycles are assumed to be year-round, with two peaks during early summer and mid-fall (Vogt, 2015; Dobrović *et al.*, 2021) from laboratory and field evidence, lasting 33–55 days (or about 5–8 weeks) until the juveniles leave their mother, with 8–9 weeks between reproductive cycles (Vogt, Tolley & Scholtz, 2004). However, some report up to 7 reproductive cycles in adults under laboratory conditions (Hossain *et al.*, 2018). Berried females reportedly comprise 7%-69% of the population (Dobrović *et al.*, 2021).

##### Mortality

Mortality in lab-reared animals was recorded as long as 1610 days, equaling about 53 months and 4.5 years, as opposed to almost 1000 days in *P. fallax* (Vogt *et al.*, 2015), when molting was the main cause of death (Hossain *et al.*, 2018). Most females spawn twice a year, sometimes three, and most females spawn seven times during their lifetime (Vogt *et al.*, 2019).

#### 2.2 | Stage matrix

The total survival rate within a stage (*Si*) was subsequently calculated using *Sx*, the survival rate between stages and advancing to the following stage, as presented in the following formula (Crouse, Crowder & Caswell, 2014):

$$S_{i}=S_{x}^{\frac{1}{d}}$$

where *Sx* was calculated as the number of individuals at stage x+1 over the number of individuals at stage x from our lab-reared population, resulting in 0.726 and 0.245 for Stage 1 and Stage 2, respectively; and *d* stands for the duration of the stage in months, which was obtained from the literature (Table 2), and equals about 2 and 8 months, respectively. Thus, the total survival rate within each stage was calculated as 0.852 for S1 and 0.838 for S2. We acknowledge that at lower rearing temperatures or in the wild, different survival percentages are likely to be observed. For S3, due to a lack of literature information, we assumed that the survival rate within the stage was the same as Stage 2 (0.245), then powered by the conservative 48 months (equal to 48 time-steps), a four-year lifespan; total survival within Stage 3 was calculated at 0.971.

In our model, based mostly on the review work of Hossain et al., (2019), medium S2 fecundity (mean ± 1 SD (range: min-max)) was 90 ± 57 (22-349) with two annual reproductive cycles, and large S3 fecundity as 155 ± 75 (10-524), while the range, with minimum of 10 eggs was obtained from Seitz et al., 2005, as it was unspecified in Hossain et al., 2019 explicitly, and lastly three annual reproductive cycles. A post-reproduction census calculation was performed for fecundity as follows:

$$Fecundity_{\frac{\#offspring}{time step}}=Mean eggs\cdot egg survival\cdot\frac{reproductive cycles_{year}}{12 months}\cdot time step\cdot mother survival to next time step$$

When the probability of the mother surviving to the next time step:

$$mother survival to next step=S_{i}^{\frac{1}{d_{i}}}$$

Thus, fecundity for a time step of 1 month:

$$Fecundity_{\frac{\#offspring}{time step}}=Mean eggs\cdot egg survival\cdot\frac{reproductive cycles_{year}}{12 months}\cdot time step\cdot{mother S}_{i}^{\frac{1}{d_{i}}}$$

And for F2 and F3:

$$F_{2}={90}_{offspring}\cdot{0.6}_{egg survival}\cdot\frac{2_{annual reproductive cycles}}{{12}_{months}}{\cdot1_{month}\cdot0.838}^{\frac{1}{8_{months}}}= 8.80$$

$$F_{3}={155}_{offspring}\cdot{0.6}_{egg survival}\cdot\frac{3_{annual reproductive cycles}}{{12}_{months}}\cdot{1_{month}\cdot0.971}^{\frac{1}{{48}_{months}}}= 23.23$$

P*i* represents the probability of surviving and staying in the same stage; G*i* represents the probability of surviving and growing from stage *i* to stage *j*; and F*i* represents fecundity in stage *i* (Crouse, Crowder and Caswell, 1987).

Probability of surviving and remaining in the stage, P*i*, required the duration in the stage and the stage-specific survival abilities (equation 1) (Crouse, Crowder and Caswell, 1987), which required: 1) the stage-specific survival probabilities - to the best of our knowledge, there is no such published data available. Similarly, the probabilities of surviving and growing from stage *i* to stage *j*, G*i*, require the same information (equation 2), and we calculated them in the same way (Table 3).

##### Equation 1: Probability of surviving and remaining in the stage, adapted from Crouse et al. (1987), where Pi is the probability of surviving and remaining in stage i, Si is the total survivorship within stage i, and di is the duration of stage i:

$$P_{i}=S_{i}\left( \frac{1-S_{i}^{d_{i}-1}}{1-S_{i}^{d_{i}}} \right)$$

##### Equation 2: Probability of surviving and growing to stage j, adapted from Crouse et al. (1987), where Gi is the probability of surviving and growing to stage j, Si is the total survivorship within stage i, and di is the duration of stage i:

$$G_{i}=\frac{S_{i}^{d_{i}}\cdot(1-S_{i})}{1-S_{i}^{d_{i}}}$$

#### 2.3 | Adjustment of *h* and *a* from one hour to one month (24 h per day × seven days a week × four weeks a month = 672 h), to model time step and theoretical offtake

$$h= {6.78}_{\frac{h}{ind}}\cdot\frac{1_{month}}{{672}_{h}}={0.010089}_{\frac{months}{individual}}$$

$$a={0.672}_{\frac{1}{h}}\cdot\frac{{672}_{h}}{1_{month}}={451.584}_{\frac{1}{month}}$$

Previous literature refers to N as prey density, and to cancel out the area part, refers to *a* in units of area/time (Rogers, 1972), although for the model – prey abundance – we shall refer to *a* as a number and can thus leave *a* in units of 1/time (Ovadia *et al.*, 2001).

Thus, the expected number of encountered small and medium *P. virginalis* per month is (see Holling Type II equation 2 as presented in (Rogers, 1972)) as follows and as incorporated into the model, here presented with the initial abundances at *t*_0_:

$$N_{offtake}=\frac{T_{t}\cdot a_{\frac{1}{t}}\cdot N_{s_{1}+s_{2}}\cdot Predator}{1+a_{\frac{1}{t}}\cdot h_{t}\cdot N_{s_{1}+s_{2}}}=\frac{1_{month}\cdot{451.484}_{\frac{1}{month}}\cdot1460\cdot40}{1+451.584\cdot0.010089\cdot1460}=3,963.24$$

The theoretical maximal individuals a prawn would predate on per monthly time step, is 99 individuals (1/h = 1/0.01 ≈ 99 individuals/month) – and for the 40 set prawns, almost 4000 individuals per month. Theoretically, the predators would reach saturation at a *P. virginalis* population size>40k. Thus, the predators should be able to prey on all prey within the monthly time step to the point of destabilizing the *P. virginalis* population.

Habitat complexity

###### Table S2: Model scenarios including predation and habitat complexity

| Scenario number | 0 | 1 | 2 | | | 3 | 4 | 5 | 6 | 7 | 8 | 9 | 10 | 11 |
| --- | --- | --- | --- | --- | --- | --- | --- | --- | --- | --- | --- | --- | --- | --- |
| Habitat complexity (% refuge) |  | | | Low | | | | Medium | | | High | | | |
| Small | 0 | 0 | 10 | | 20 | | 30 | 40 | 50 | 60 | 70 | 80 | 90 | 100 |
| Medium | 0 | 0 | 0 | | 0 | | 0 | 10 | 20 | 30 | 40 | 50 | 60 | 70 |
| Large | 0 | 0 | 0 | | 0 | | 0 | 0 | 0 | 0 | 10 | 20 | 30 | 40 |
| Predator presence | 0 | 1 | 1 | | 1 | | 1 | 1 | 1 | 1 | 1 | 1 | 1 | 1 |

### 3 | Predation experiment

#### Table S3: Results of the Cox proportional hazards statistical analysis for a field-sized *M. rosenbergii* against five small *P. virginalis* experiment, with predator presence as an explanatory variable.

| **Whole model statistics:** n = 220, number of death events = 148  Wald test = 70.43, df = 1, p **< 0.001**  Robustness = 39.6, **p < 0.001** | | | | | |
| --- | --- | --- | --- | --- | --- |
| **Parameter** | **coef** | **Exp(coef)** | **Robust SE** | **Z** | ***P* value** |
| Predator presence | 4.343 | 76.9866 | 0.517 | 8.392 | **< 0.001** |
| Control (no predator) |  | (-coef) 0.0129 |  |  |  |

### 4 | Size gradient predation 1:1 experiment

#### Table S4: Frequency of observed death events from the 1:1 predation experiment – number of times a decapod was predated in a size combination, over the total number of replicates, in each size combination (n combinations = 75). Size combination abbreviations are explained in detail in Materials and Methods, Size gradient predation 1:1 experiment (section 2.2): Mr stands for *M. rosenbergii*, Pv stands for *P. virginalis*, S stands for small, M stands for medium, L stands for large, and F stands for “field size”, | stands for “vs.”.

| Size combination | MrS \| PvS | MrS \| PvM | MrS \| PvL | MrM \| PvS | MrM \| PvM |
| --- | --- | --- | --- | --- | --- |
| *M. rosenbergii* | 0/7 | 0/8 | 0/8 | 0/8 | 0/8 |
| *P. virginalis* | 2/7 | 1/8 | 0/8 | 4/8 | 0/8 |
| Size combination | MrM \| PvL | MrL \| PvS | MrL \| PvM | MrL \| PvL | MrF \| PvS |
| *M. rosenbergii* | 0/7 | 0/7 | 0/8 | 0/7 | 0/7 |
| *P. virginalis* | 1/7 | 7/7 | 5/8 | 0/7 | 7/7 |
| Size | Control S | Control M | Control L | Control F |  |
| *M. rosenbergii* | 0/10 | 1/10 | 0/10 | 0/9 |  |
| *P. virginalis* | 0/10 | 0/10 | 0/10 | --- |  |

#### Table S5: Binomial logistic regression results for 1:1 predation experiment

| **Term** | **β** | **SE** | **z** | **Odds ratio** | **CI 2.5%** | **CI 97.5%** | ***P*** |
| --- | --- | --- | --- | --- | --- | --- | --- |
| Intercept | -3.829 | 1.037 | -3.690 | 0.022 | 0.0028 | 0.166 | < 0.001 |
| Mass ratio | 1.371 | 0.417 | 3.285 | 3.940 | 1.738 | 8.930 | 0.00102 |
| **Random factor** | **Variance** | **SD** |  |  |  |  |  |
| Experimental block (intercept) | 0.332 | 0.576 |  |  |  |  |  |

### 5 | Model for isolated systems - results

#### Table S6: General matrix form (left), sensitivity (middle) and elasticity (right) matrices

| General form | | |  | Sensitivities | | |  | Elasticities | | |
| --- | --- | --- | --- | --- | --- | --- | --- | --- | --- | --- |
| P1 | F2 | F3 |  | 0.4369 | 0.0962 | 0.0031 |  | 0.0783 | 0.3301 | 0.0286 |
| G1 | P2 |  |  | 2.3482 | 0.5171 | 0.0169 |  | 0.3586 | 0.1584 | 0.0000 |
|  | G2 | P3 |  | 6.3637 | 1.4013 | 0.0459 |  | 0.0000 | 0.0286 | 0.0174 |

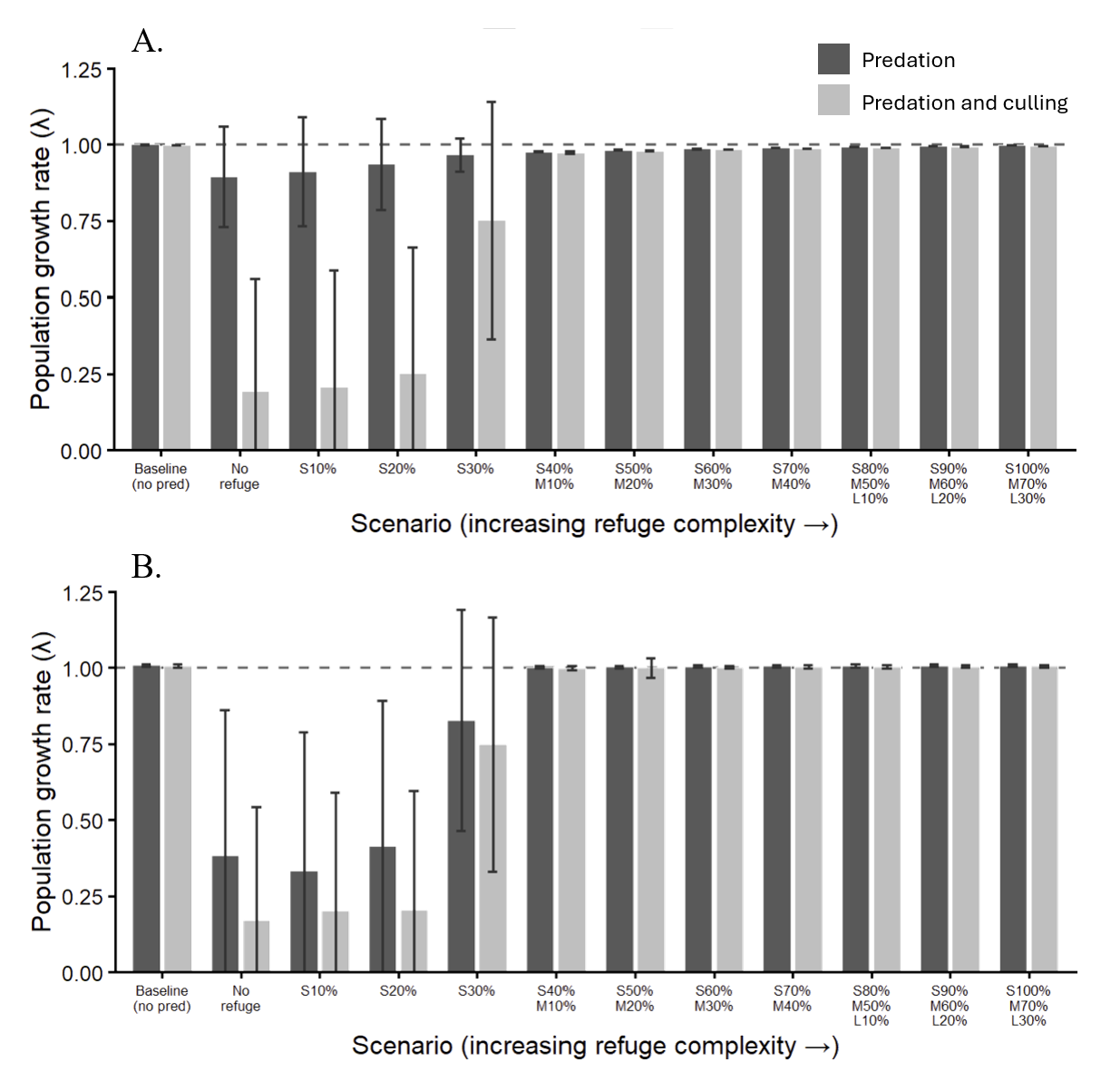

#### Figure S2: Population growth rate (mean ± 1 SD) depending on habitat complexity scenario, by predation (dark gray) and predation and culling (light gray) treatments, for late intervention (panel A) and early intervention (Panel B).

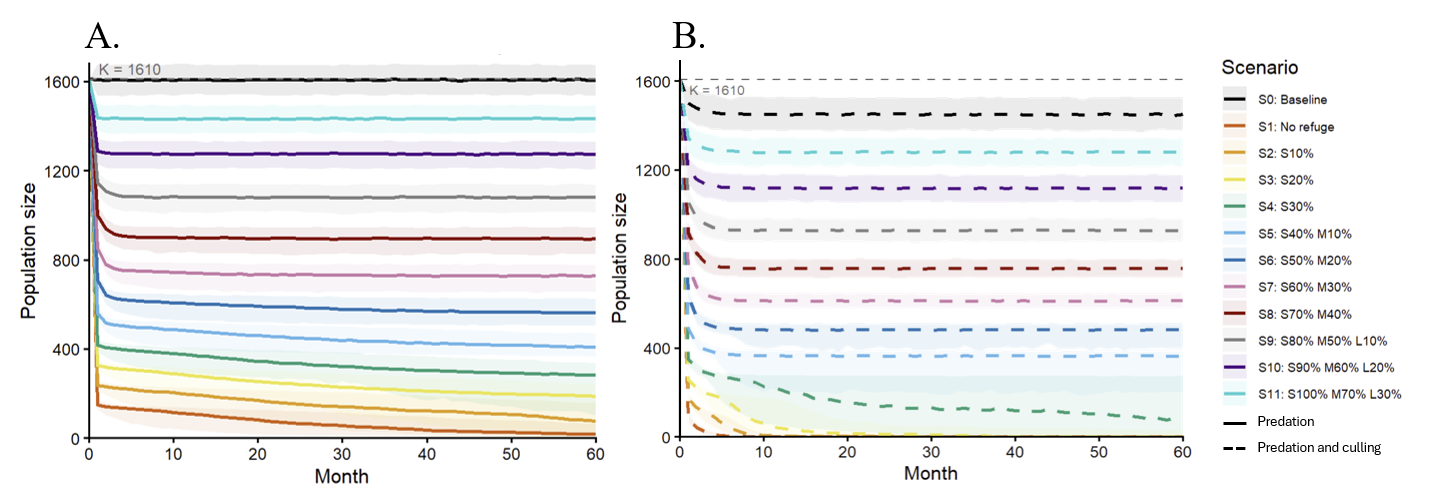

#### Figure S3: The change in the total number of *P. virginalis* individuals over time (months) by habitat complexity scenario (colors), for predation (panel A), symbolized by a solid line, and predation and culling (panel B), symbolized by a dashed line.

#### Table S7: Summary table of *P. virginalis* stage (Stage 1 = small, Stage 2 = medium, Stage 3 = large) and total population abundance (mean ± 1 SD) at t=60 months, population growth rate λ (mean ± 1 SD), and proportion of extirpated trajectories (Ext%), by scenario number (for details, see Table S2). This table presents the results of IPM intervention when the *P. virginalis* population is established. P – predation; P+C – predation and culling.

| Scenario | Treatment | Small | Medium | Large | Total | λ | Ext% |
| --- | --- | --- | --- | --- | --- | --- | --- |
| 0 | --- | 889.6 ± 29.3 | 570 ± 24.6 | 146.9 ± 14.5 | 1606.4 ± 41 | 1.0000 ± 0. 0004 | 0% |
|  | C | 888.8 ± 30.1 | 527.6 ± 32.5 | 33.6 ± 7.8 | 1450 ± 43.7 | 0.9981 ± 0.0005 | 0% |
| 1 | P | 0 ± 0 | 0 ± 0 | 23.3 ± 20.9 | 23.3 ± 20.9 | 0.8950 ± 0.1662 | 3.3% |
|  | P+C | 0 ± 0 | 0 ± 0 | 0.2 ± 0.4 | 0.2 ± 0.4 | 0.1936 ± 0.3659 | 78.1% |
| 2 | P | 53.7 ± 32.9 | 0 ± 0 | 24.4 ± 22.3 | 78.1 ± 51.7 | 0.9111 ± 0.1794 | 3.7% |
|  | P+C | 0.7 ± 1.6 | 0 ± 0 | 0.2 ± 0.4 | 0.9 ± 1.9 | 0.2069 ± 0.3799 | 77.1% |
| 3 | P | 137.7 ± 56.8 | 0 ± 0 | 22.3 ± 20.2 | 159.9 ± 70.2 | 0.9362 ± 0.1504 | 2.5% |
|  | P+C | 5.9 ± 14.7 | 0 ± 0 | 0.2 ± 0.4 | 6.2 ± 15 | 0.2518 ± 0.4121 | 72.8% |
| 4 | P | 241.5 ± 57.1 | 0 ± 0 | 24 ± 21.7 | 265.4 ± 68.2 | 0.9665 ± 0.0536 | 0.3% |
|  | P+C | 109.5 ± 101.7 | 0 ± 0 | 0.2 ± 0.4 | 109.7 ± 101.8 | 0.7523 ± 0.3895 | 21.1% |
| 5 | P | 352.7 ± 19.2 | 14.6 ± 1.9 | 44.5 ± 26.7 | 411.8 ± 35.2 | 0.9775 ± 0.0015 | 0% |
|  | P+C | 321.8 ± 63.3 | 12.8 ± 2.8 | 1.9 ± 0.7 | 336.5 ± 64.2 | 0.9738 ± 0.0039 | 0% |
| 6 | P | 444.3 ± 17.4 | 41 ± 4.2 | 78.5 ± 33 | 563.8 ± 37.3 | 0.9826 ± 0.0011 | 0% |
|  | P+C | 435.2 ± 33.8 | 36.9 ± 5 | 3.3 ± 1.1 | 475.5 ± 64.2 | 0.9798 ± 0.0013 | 0% |
| 7 | P | 533.4 ± 16.9 | 80.9 ± 8.1 | 109.3 ± 32.4 | 723.5 ± 36.8 | 0.9867 ± 0.0009 | 0% |
|  | P+C | 533.5 ± 19.1 | 74.7 ± 8.1 | 5.6 ± 1.7 | 613.8 ± 21.3 | 0.9840 ± 0.0006 | 0% |
| 8 | P | 623.4 ± 21.2 | 141.3 ± 13.2 | 127.7 ± 25.9 | 829.4 ± 36.6 | 0.9902 ± 0.0007 | 0% |
|  | P+C | 623.1 ± 20.7 | 127.8 ± 13.9 | 9 ± 2.7 | 759.9 ± 25.7 | 0.9876 ± 0.0006 | 0% |
| 9 | P | 790.9 ± 23.7 | 228.6 ± 20.5 | 138.7 ± 20.7 | 1077.2 ± 37.5 | 0.9933 ± 0.0006 | 0% |
|  | P+C | 711.9 ± 23.8 | 203.1 ± 21.3 | 13.5 ± 3.5 | 928.5 ± 31.4 | 0.9909 ± 0.0006 | 0% |
| 10 | P | 799.9 ± 26.8 | 329.8 ± 17.7 | 142.5 ± 17.8 | 1272.1 ± 36.4 | 0.9961 ± 0.0005 | 0% |
|  | P+C | 800.6 ± 27.6 | 297.5 ± 23.9 | 19.5 ± 4.9 | 1117.6 ± 36.1 | 0.9939 ± 0.0005 | 0% |
| 11 | P | 889.6 ± 30.7 | 397.8 ± 17.1 | 145 ± 17.3 | 1432.3 ± 38.3 | 0.9980 ± 0.0004 | 0% |
|  | P+C | 889.7 ± 31.1 | 366.7 ± 23.1 | 23.5 ± 5.3 | 1280 ± 39.8 | 0.9962 ± 0.0005 | 0% |
